# Inferring spatially varying intercellular and intracellular signaling via hierarchical graph neural networks

**DOI:** 10.64898/2026.12.11.773346

**Authors:** Yurui Li, Ziyu Yu, Xingcai Zhang, Haohan Wang

**Affiliations:** School of Information Sciences, University of Illinois Urbana-Champaign, Champaign, 61820, IL, USA; School of Medicine, Stanford University, Stanford, 94305, CA, USA; School of Engineering, University of California, San Diego, La Jolla, 92093, CA, USA

**Keywords:** Spatial transcriptomics, Cell-cell communication, Gene regulatory network (GRN), Graph neural network, AI (Artificial intelligence)

## Abstract

Cellular behavior in tissue microenvironments arises from tightly coupled extracellular signaling and intracellular gene regulation that vary across space. Jointly considering these spatially varying processes is essential for capturing the signaling–regulatory mechanisms, whereas existing methods treat them in isolation or at coarse resolution, obscuring the origins of transcriptional responses and limiting the characterization of microenvironment-driven heterogeneity. Here, we introduce HEISN (Hierarchical Extracellular–Intracellular Signaling Network), enabling jointly inferring single-cell or spot-level cell–cell communication (CCC) and gene regulatory networks (GRNs) from spatial transcriptomics data. HEISN integrates intracellular regulatory graphs with intercellular ligand–receptor signaling graphs, enabling these two levels of signaling and regulation to dynamically interact and co-update during model training. On simulated data, HEISN outperforms existing methods in accuracy and robustness. Applications to oral squamous cell carcinoma and Alzheimer’s disease reveal spatially organized cellular activity patterns and disease-associated changes, highlighting heterogeneous signaling and regulatory programs across disease contexts.

## Introduction

It is necessary to jointly study cell–cell communication (CCC) and gene regulatory networks (GRNs), given the spatially heterogeneous, context-dependent, and mutually influential nature of these processes. GRNs are dynamic and context-dependent, varying across space in response to local microenvironmental cues and governing cellular behavior and function. Even within the same cell type, spatially heterogeneous neighborhoods can induce slightly different regulatory programs, leading to cell-specific GRNs shaped by local interactions. A primary mechanism through which the microenvironment influences intracellular regulation is CCC, whereby extracellular signals mediated by secreted ligands and cell-surface receptors are transmitted into intracellular signaling processes that modulate transcription factor activity and reprogram GRNs [1, 2]. In turn, GRN-driven changes in gene expression and protein production can alter cellular states and generate new signaling factors, feeding back to reshape intercellular communication and the surrounding microenvironment, establishing a mutually influential and spatially dynamic pattern [3–5]. Recent advances in spatial transcriptomics, including spot-based platforms (e.g., 10x Genomics Visium [6], Slide-seq [7]) and single-cell–resolution methods (e.g., MERFISH [8], seqFISH [9]), measure gene expression while preserving cellular spatial context, providing an opportunity to study this coupled signaling–regulatory landscape at cell or spot resolution. As a result, jointly studying these processes at high spatial resolution enables a functional understanding of cellular activities beyond gene expression alone, revealing how signaling and regulatory programs vary across microenvironments. Such insights are particularly valuable for disease studies, as they facilitate the investigation of disease mechanisms and spatially heterogeneous progression, for example gradual cellular transitions across normal and diseased tissue regions, and may further inform future studies of disease treatment and therapeutic target discovery.

However, most existing methods still infer CCC and GRNs as separate tasks or operate at a coarse resolution, even though they are mutually influential and spatially dynamic. Treating CCC and GRN inference independently introduces fundamental limitations on both sides. GRN inference methods that ignore intercellular signaling confound context-driven transcriptional responses with intrinsic regulatory interactions, while CCC inference methods that neglect downstream gene regulation cannot assess whether inferred signaling interactions elicit functional transcriptional programs. In addition, coarse-resolution modeling obscures spatially heterogeneous CCC and GRN variations driven by local microenvironmental differences or disease perturbations. Consequently, existing approaches fail to capture the full, mutually influential signaling–regulatory pathway underlying spatially dynamic cellular interactions. These challenges motivate integrative frameworks that jointly model intercellular signaling and intracellular regulation at high spatial resolution and frame the limitations of existing CCC and GRN inference methods discussed next.

Early CCC inference methods developed for scRNA-seq and spatial transcriptomics data [10–13], typically rely on averaged gene expression at the cell-type or cluster level, limiting their ability to capture dynamic interactions driven by local contextual neighborhoods. Later approaches attempt to improve resolution by incorporating contextual information from neighboring cells through proximity-based strategies [14], spatial optimal transport frameworks [15, 16], and spatial graph–based statistical and deep learning models [17–20]. Beyond treating CCC inference as an isolated task, several methods incorporate downstream intracellular transcription factor and target gene activities [2, 21–23]. However, these approaches still primarily infer CCC at the cell-type or cluster level rather than at true single-cell or spot resolution. Similarly, major limitations of existing GRN inference methods lies in their resolution and contextual awareness. Many widely used approaches [24–27] infer GRNs shared across cell populations, while only a limited number aim to reconstruct cell- or spot-specific GRNs, particularly in spatial transcriptomics data. These methods infer cell- or spot-specific GRNs by modeling gene–gene dependencies [28–30], causal relationships [31, 32], or spatial neighborhood context [33, 34]. Few methods have attempted to integrate intercellular signaling with GRN inference. CLARIFY uses cell–cell interaction information to refine cell-specific GRNs, but represents intercellular communication at the cell-pair level and does not resolve the specific ligand–receptor interactions underlying each cell–cell interaction [35]. SpaGRN links extracellular signaling with TF–target regulation, but performs inference at the cell-type or spatial-domain level rather than at single-cell or spot resolution [36].

Although CCC and GRN inference are mostly treated as separate tasks by current methods, they share fundamental limitations and opportunities. Many existing methods operate at the cell-type or cluster level, which obscures fine-grained, dynamic regulatory, and signaling heterogeneity. Meanwhile, spatial transcriptomics offers a natural opportunity to improve inference resolution by providing rich spatial and neighborhood context for both intercellular and intracellular interactions, yet this information remains underexploited by current methods. Cell- or spot-specific GRN inference methods often rely on latent feature similarity rather than spatial neighborhoods, while CCC inference methods frequently incorporate spatial information through simple distance-based constraints that fail to capture broader spatial context. Moreover, by modeling CCC and GRN inference independently, these methods typically treat gene expression as a proxy for microenvironmental context without modeling upstream ligand–receptor signaling or downstream transcriptional regulation, despite the fact that intercellular signaling and intracellular regulation are tightly coupled and mutually influential. Although some recent methods begin to incorporate downstream TF–target regulation into CCC inference or integrate neighborhood signaling to inform GRN inference, these approaches remain focused on one component of the signaling–regulatory system, without explicitly modeling their coordinated relationship across spatial contexts, and are still largely limited to cell-type or domain-level resolution. Consequently, there remains a lack of unified frameworks that simultaneously leverage spatial neighborhood context and integrate intercellular signaling with intracellular regulatory inference at high resolution.

To overcome the limitations mentioned above, we propose a two-layer graph neural network-based framework, HEISN, for joint CCC and GRN inference by modeling the **H**ierarchical **E**xtracellular and **I**ntracellular **S**ignaling **N**etwork in spatial transcriptomics dataset. The information of intracellular gene activities is transmitted and updated through neighborhood intercellular signaling pathway, enabling the inference of spatially varying GRNs and CCC in single-cell or spot level. Through this hierarchical design, intercellular and intracellular information mutually inform and reinforce each other during training, allowing the model to capture a more comprehensive representation of the tissue microenvironment. To benchmark HEISN against existing CCC and GRN inference methods, we expanded the simulation tool, scMultiSim [37], to incorporate ligand-to-target gene signaling pathways, simulating how signals from neighboring cells influence regulatory relationships within recipient cells. Using these simulated datasets, we demonstrate that HEISN consistently outperforms competing methods in both CCC and GRN inference. We further applied HEISN to spatial transcriptomics data from oral squamous cell carcinoma (OSCC) and Alzheimer’s disease (AD), showing that it generalizes across technologies with different spatial resolutions, including Visium and MERFISH, and effectively identifies disease-associated signaling alterations across spatial contexts.

## Results

### Overview of HEISN method

Intercellular communication and intracellular gene regulation dynamically influence one another across space, jointly shaping tissue function. Analyzing these processes separately obscures how microenvironmental interactions and regulatory programs work together to shape transcriptional states and limits the resolution of their coupled dynamics. To address this, we developed HEISN, a hierarchical graph neural network framework that jointly models and infers intercellular ligand–receptor signaling and intracellular gene regulatory networks (Fig. 1a). Through reciprocal message passing between intercellular signaling graphs and intracellular regulatory embeddings, HEISN enables these two levels to co-evolve during training, capturing spatially varying signaling and regulatory patterns at cell or spot resolution from spatial transcriptomics data. The framework requires only spatial coordinates and gene expression matrices, allowing it to generalize across platforms and resolutions, including spot-based, single-cell, and simulated datasets. Initial intercellular and intracellular graphs are derived from prior ligand–receptor signaling and intracellular regulatory knowledge, providing biologically informed starting points for joint inference.

**Fig. 1.**
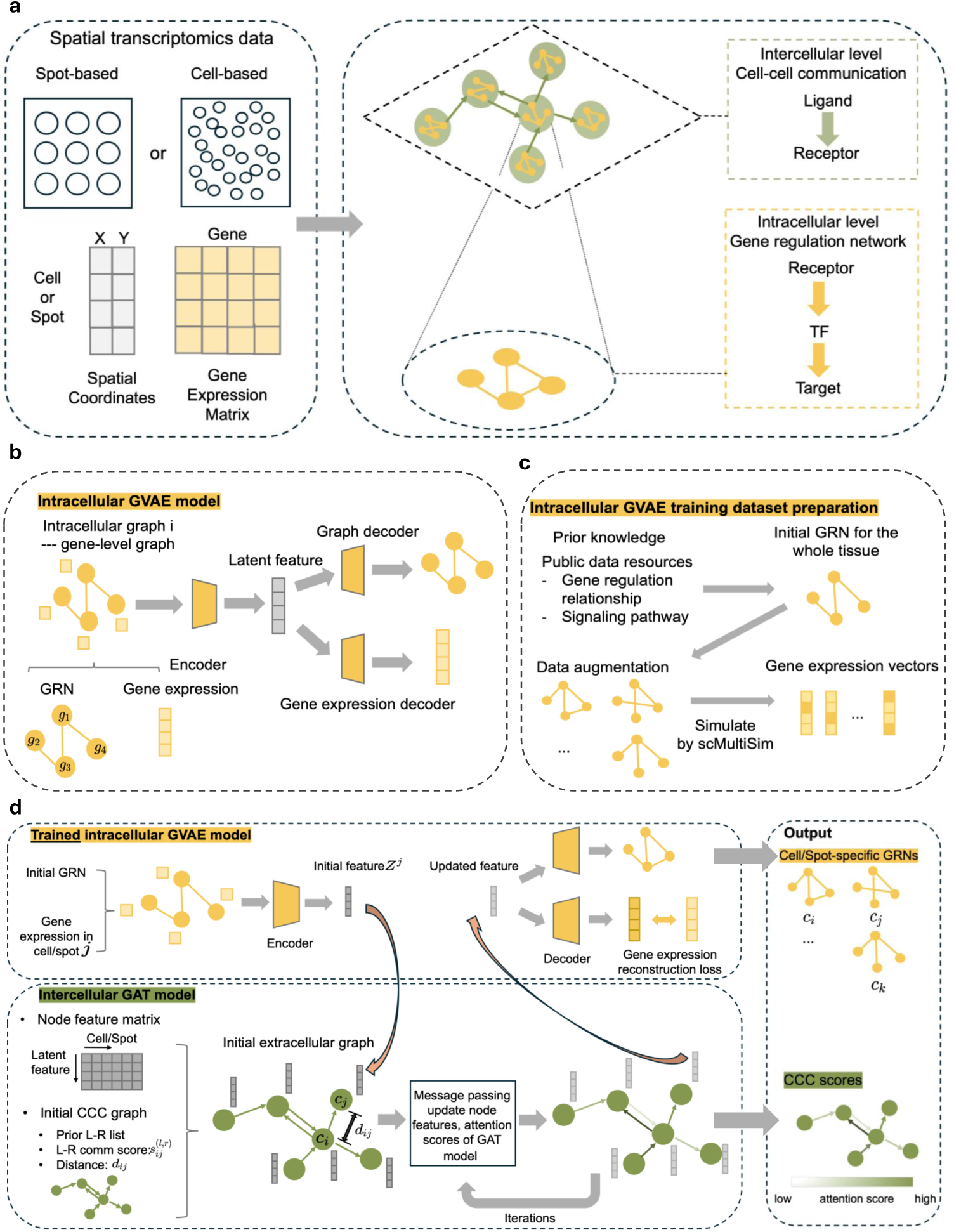
Overall framework of the HEISN method. (a) The hierarchical graph structure in HEISN for spatially resolved CCC and GRN inference from spatial transcriptomics datasets. (b) The intercellular VGEA model. HEISN models the intracellular gene graph of each cell or spot *i* as a combination of gene expression and GRN at this location. The intracellular VGAE encodes intracellular graphs into embeddings and reconstructs embeddings back to both graph structures (GRNs) and node features (gene expression). (c) The training dataset preparation process for the intracellular VGAE. The training dataset is built based on the simulated gene expression using scMultiSim from the GRNs augmented based on the initial whole tissue GRN. (d) The hierarchical training process for inter- and intra-cellular level. The encoder in trained VGAE encodes the intracellular information into embeddings, which are injected into the intracellular graph as node features, while the decoder works to recover the updated embedding through message passing training to GRN and gene expression, and utilizes the gene expression reconstruction loss to supervise the continuous message passing process in the intercellular graph. The trained attention scores represent predicted communication strength, and the final node features are decoded to cell/spot-specific GRNs through the VGAE decoder.

At the intracellular level, HEISN models the intracellular graph of each cell or spot *i* as 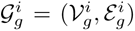, where nodes correspond to genes and edges represent regulatory interactions, jointly encoding local gene expression and GRNs to capture intracellular activity and interactions (Fig. 1b). The node set 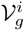 contains *M* genes 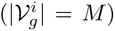, each represented by its expression value as the node feature, forming a node feature vector 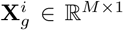. The edge set 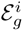 encodes signaling and regulatory relationships between genes derived from the corresponding GRN of cell or spot *i*.

Within cells or spots, gene expression profiles vary in response to changes in gene regulatory relationships. To capture this dependency, we aim to model the coupling between the structure of intracellular regulatory networks 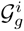 and gene expression values 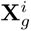, and to extract compact representations that summarize intracellular activity. Since graph neural networks (GNNs) map graphs into low-dimensional latent spaces while preserving structural information and node feature relationships, we employ a GNN-based variational graph autoencoder (VGAE) [38] with an additional gene expression decoder to jointly learn network structure and gene expression correlation patterns in a self-supervised manner. The VGAE encodes intracellular graphs into latent embeddings **Z***_g_* and reconstructs both graph structure (GRNs) and node features (gene expression) from these embeddings [39].

Due to the limited availability of experimentally validated, high-resolution GRNs, the VGAE training dataset consists of paired network–expression data {G*_g_,* **X***_g_*}, where gene expression is simulated from specific regulatory networks augmented from an initial tissue-level GRN (Fig. 1c). Starting from an initial GRN derived from prior biological knowledge, data augmentation produces a collection of networks that maintain a common global structure while introducing local variability, enabling the modeling of spatially dynamic GRN induced by heterogeneous microenvironments. To generate biologically meaningful gene expression corresponding to the simulated GRNs, we employ scMultiSim [37], a kinetic modeling framework that incorporates cell identities and gene-level regulatory mechanisms in spatial transcriptomics data generation. Training the VGAE on this dataset therefore preserves prior regulatory knowledge while ensuring biological consistency between GRN structure and gene expression.

At the intercellular level, HEISN constructs a signaling graph *G_c_* = (*V_c_,* E*_c_*), where nodes V*_c_* correspond to cells or spots in the tissue and edges E*_c_* represent potential ligand–receptor signaling links between neighboring nodes (Fig. 1d). In the initial intercellular graph, a directed edge from node *i* to node *j* for a given ligand–receptor pair is defined when the two nodes are spatial neighbors (within a distance threshold) and the ligand in cell *i* and receptor in cell *j* are co-activated, as measured by a ligand–receptor expression-product score. To integrate gene-level regulatory dynamics with cell-level signaling, dynamic gene activities are incorporated into the intercellular signaling network as the node feature for each cell or spot *i* using the intracellular graph embedding learned by the trained VGAE.

To model heterogeneous intercellular signaling, HEISN employs a graph attention network (GAT) [40], which enables edge-specific attention weighting and captures variable contributions of ligand–receptor interactions between neighboring cells. While several CCC inference methods, such as CellNEST [20] and DeepTalk [19], also adopt attention-based architectures, HEISN further introduces a message-passing training strategy that propagates information across both intercellular and intracellular graphs, allowing features at the two levels to be jointly updated in a biologically motivated manner. During training, intracellular embeddings (node features) are updated by aggregating information from neighboring cells through intercellular signaling edges, while attention scores on intercellular edges are simultaneously updated by incorporating intracellular dynamic gene activity information.

The updated intracellular embeddings are subsequently decoded by the VGAE decoder to reconstruct both gene expression profiles and cell- or spot-specific GRNs. The gene expression reconstruction loss is used to supervise the hierarchical training process and to guide the update of intercellular attention scores in subsequent message-passing iterations. By training the entire hierarchical model to reconstruct ground-truth gene expression from intracellular embeddings, HEISN is encouraged to capture cell- or spot-specific GRNs within node representations, leveraging the intrinsic coupling between GRN structure and gene expression learned by the VGAE. In this manner, attention scores on intercellular edges are also supervised to reflect how local ligand–receptor signaling patterns are associated with variation in intracellular regulatory representations.

In this hierarchical framework, the trained VGAE serves as the key connection between the intracellular and intercellular graph levels. The VGAE encoder embeds intracellular information into latent representations, which are injected into the intercellular graph as node features. During message-passing training on the intercellular graph, these embeddings are updated through cell–cell signaling. The VGAE decoder then reconstructs the updated embeddings into GRNs and gene expression profiles, and the gene expression reconstruction loss is used to supervise the iterative message-passing process on the intercellular graph. Through this design, CCC inference and dynamic GRN inference mutually reinforce each other. CCC strength is learned not only from spatial neighborhood relationships, but also from gene-level regulatory interactions and expression states within neighboring cells or spots, providing additional intracellular context for prioritizing candidate intercellular interactions. At the same time, intracellular embeddings are updated with reference to neighborhood signaling patterns, incorporating information from candidate ligand–receptor interactions in neighboring cells into the regulatory representations of recipient cells. The reconstruction of gene expression further constrains these updates, enabling cell- or spot-specific refinement of intracellular states according to downstream regulatory responses to CCC.

### Benchmarking HEISN with existing GRN and CCC inference methods on simulated data

Since experimentally validated spatially varying GRNs and CCC networks are generally unavailable at single-cell or spot resolution, we benchmarked HEISN using simulated spatial transcriptomics data generated with scMultiSim [37]. As the original scMultiSim framework models CCC and GRNs as separate components without explicitly linking intercellular signaling to intracellular regulation, we extended the simulation process to incorporate ligand-to-target signaling pathways that connect neighborhood ligand–receptor interactions with regulatory changes in recipient cells. We used the extended simulation tool to benchmark our model against other existing methods focused on either CCC or GRN inference (Fig. 2). For benchmarking GRN inference, we compared our method with GRNBoost2, locCSN, CeSpGRN, locaTE and SVGRN. GRNBoost2 represents state-of-the-art cell-type–level GRN inference, while the others are representative approaches for reconstructing cell- or spot-specific regulatory networks under different modeling assumptions, including statistical dependency–based, spatially informed, and cell-state manifold-based frameworks. The main comparison in Fig. 2 uses the primary benchmark configuration for each method, as described in the Methods. We used an evaluation strategy based on the BEELINE network benchmarking framework [41] and used AUPRC ratio and early precision ratio (EPR) to evaluate both CCC and GRN inference. The AUPRC ratio normalizes the observed area under the precision–recall curve by the expected value under random ranking, whereas EPR normalizes early precision (EP) by its corresponding random expectation. EP is defined as the proportion of ground-truth edges recovered above a score cutoff determined by the number of ground-truth edges. For both metrics, the random expectation corresponds to the ground-truth edge density within the evaluation space, such that a ratio of 1 represents random-level performance.

**Fig. 2.**
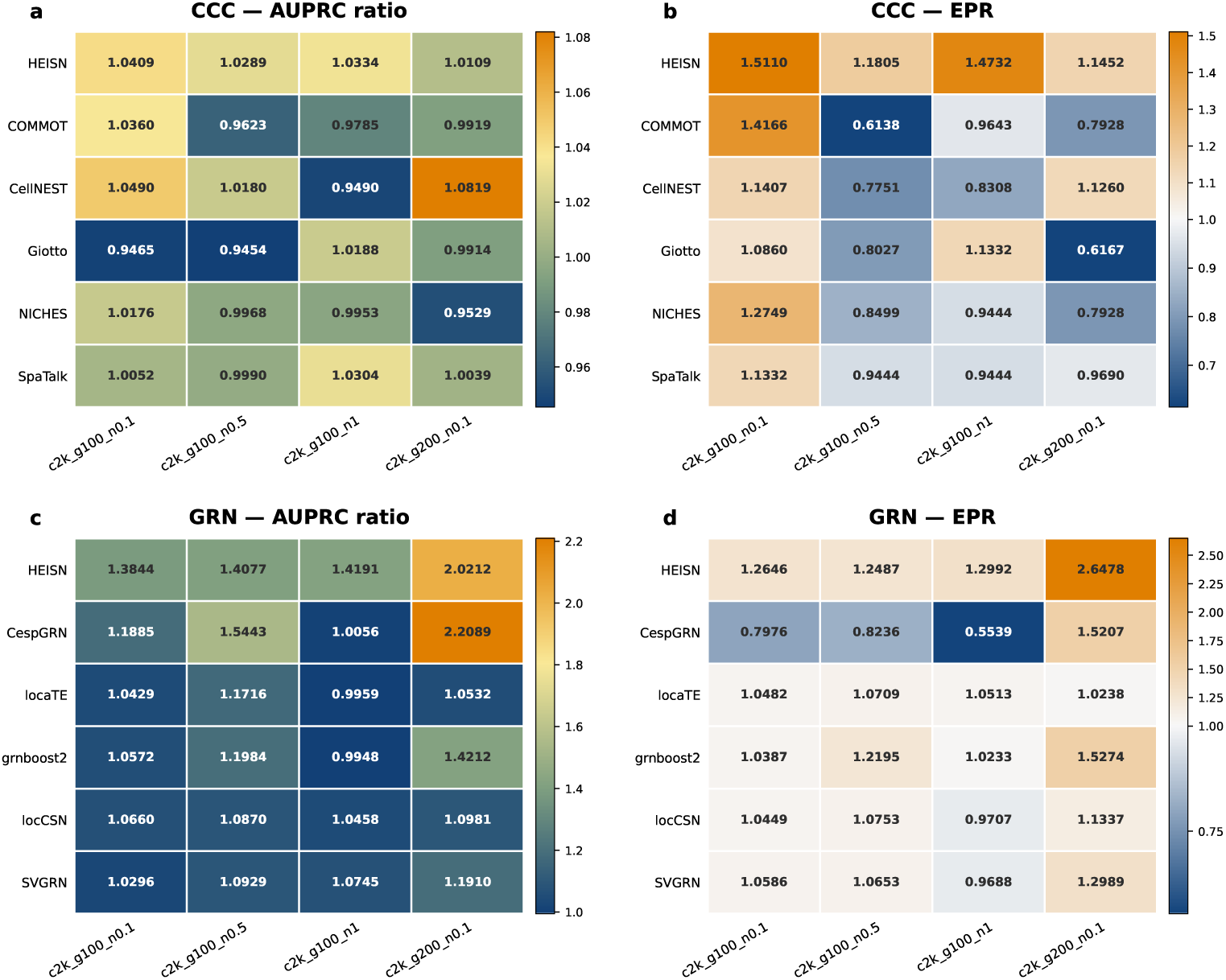
Benchmarking results on simulation datasets. (a) CCC inference performance evaluated by AUPRC ratio. (b) CCC inference performance evaluated by EPR. (c) GRN inference performance evaluated by AUPRC ratio. (d) GRN inference performance evaluated by EPR.

For the comparison of CCC inference methods, we benchmarked our approach against COMMOT, CellNEST, Giotto, NICHES, and SpaTalk. Among these, NICHES, COMMOT, and CellNEST perform CCC inference at the single-cell or spot level, representing methods based on k-nearest neighbors, optimal transport, and graph neural networks, respectively. Giotto and SpaTalk are cell-type–level CCC inference methods, where Giotto relies on a spatial proximity graph, and SpaTalk incorporates downstream intracellular interactions. We used the same evaluation metrics as in the GRN evaluation, AUPRC ratio and EPR, to compare CCC inference results.

We evaluated our method under multiple simulation settings. Three experiments used 2,000 cells and 100 genes with varying noise levels (0.1, 0.5, and 1.0) to model inherent gene expression noise. An additional experiment increased the gene number to 200, introducing more complex CCC and GRN structures through a larger set of ligand–receptor and TF–target interactions. Across these experiments, HEISN achieved mean EPR values above 1 in all CCC settings and showed the highest mean EPR among the compared methods. For AUPRC ratio, HEISN achieved the highest performance in two simulation settings and remained close to the best-performing methods in the other two. For GRN inference, HEISN similarly showed the highest mean EPR across the four settings, while its AUPRC ratio was comparable to the top-performing methods across simulation settings.

### HEISN identifies spatially heterogeneous signaling and regulatory patterns across OSCC tumor architectures

Tumor microenvironment (TME) is highly heterogeneous, where complex interactions inside and across diverse cells drive tumor initiation, progression, and invasion. The interplay between cancer cell gene dysregulation and communication with the surrounding cells drives a continuous process of TME remodeling that is critical for cancer progression and a major barrier to effective therapy [42, 43]. To better understand the TME’s spatial architecture, we applied HEISN to an oral squamous cell carcinoma (OSCC) Visium sample, which provides a mixture of noncancerous and tumor cells and the spatial organization of malignant cells, including the tumor core (TC), transitory region, and leading edge (LE) [44]. This spatial architecture allows us to examine how spot-level communication and gene regulatory programs shift across tumor zones, reflecting gradients of malignancy and microenvironmental influence. Using our model, we reveal how signaling and regulatory relationships evolve from the tumor center to the invasive front, providing insights into regional functional divergence and interaction patterns associated with tumor progression and heterogeneity in OSCC.

To characterize transcriptional regulatory patterns associated with tumor spatial architecture, we evaluated the predicted interaction strengths of TF–target candidate pairs defined by prior regulatory annotations across the noncancer, tumor core, transitory, and leading edge regions. HEISN estimates the interaction strength of these prior-defined candidate relationships, and we identified 86 pairs showing significant region-dependent variation, which were further ranked by regional variability (Methods). Among the top 10 pairs (Fig. 3c), several pairs, including ELF3–SPRR3, FOSL2–TIMP1, IRF3–CCL5, CEBPB–HBB, and TWIST1-ICAM1 showed the highest interaction strengths in the tumor core, gradually decreasing through the transitory and leading edge regions and reaching the lowest levels in noncancerous areas. This spatial pattern is consistent with progressive transcriptional reprogramming during tumor expansion and microenvironmental remodeling.

**Fig. 3.**
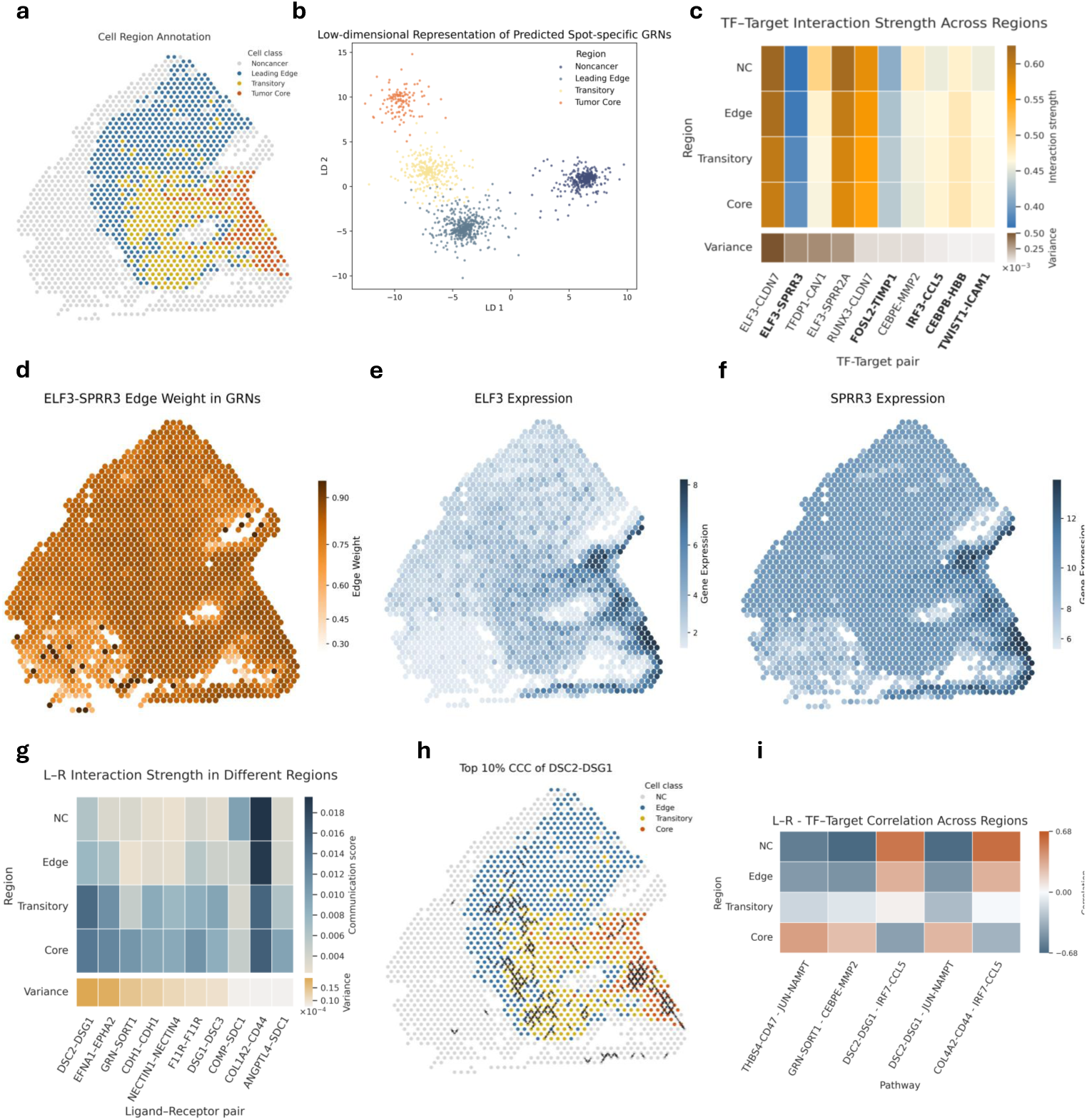
HEISN identifies spatially heterogeneous signaling and regulatory patterns across OSCC tumor architectures. (a) Spot region annotations for the noncancer, leading edge, transitory, and tumor core regions. (b) Low-dimensional representation of predicted spot-specific GRNs learned by the model, obtained using linear discriminant analysis (LDA) for dimensionality reduction. (c) Heatmap of the top 10 architecture-dependent regulatory pairs across the noncancer, tumor core, transitory, and leading edge regions, ranked by cross-region variability. Regulatory pairs exhibiting higher interaction strength in more central tumor regions are shown in bold. (d) Spatial distribution of the predicted interaction strength of the TF–target pair ELF3–SPRR3 across the tissue. (e–f) Spatial gene expression patterns of ELF3 and SPRR3, respectively. (g) Heatmap of the top 10 disease-influenced ligand–receptor pairs in OSCC, ranked by the variance of their predicted communication strength across the four spatial regions. (h) Spatial visualization of the top 10% strongest inter-spot communications mediated by the DSC2–DSG1 ligand–receptor pair across the tissue. (i) Heatmap of regional correlations for the top five ligand-to-target signaling pathways exhibiting the highest variance in correlation strength across regions and showing a strong correlation in at least one region.

From the predicted interaction strength of ELF3–SPRR3 (Fig. 3d), this interaction is strongest in the tumor core region and progressively weaker in the transitory and noncancer regions. The gene expression of ELF3 and SPRR3 also exhibits elevated levels around the tumor core (Fig. 3e,f). Previous studies have reported coordinated dysregulation of these genes in OSCC and have linked their altered expression to advanced disease and poor prognosis [45, 46]. This spatial pattern suggests that the ELF3–SPRR3 regulatory association is selectively reinforced in the tumor core, where tumor cells experience the strongest microenvironmental constraints. The FOSL2–TIMP1 and IRF3–CCL5 interaction link inflammatory signaling to tumor aggressiveness. FOSL2 maintains a pro-inflammatory TME that promotes DNA damage and genomic instability [47], while TIMP1 promotes cancer cell growth, invasion and even metastasis through cytokine-like functions [48]. IRF3 activation drives type I interferon and cytokine production involved in immunomodulation [49] and is linked to cancer prognosis [50, 51]. Meanwhile, CCL5 is overexpressed in OSCC and promotes tumor cell proliferation, invasion, and metastasis, consistent with its elevated expression in the tumor core [52]. In the CEBPB–HBB interaction, CEBPB is also upregulated in OSCC and promotes progression via NF-*κ*B signaling [53, 54], while HBB is shown aberrantly expressed in multiple carcinomas [55]. Their stronger predicted association in the tumor core is consistent with an inflammatory, matrix-remodeling, and immunosuppressive microenvironment that supports aggressive tumor behavior, with interaction strength gradually diminishing toward the transitory, leading-edge, and non-cancer regions as these pathological pressures weaken.

To identify disease-influenced inter-spot communication in OSCC, we quantified and ranked L–R pairs by the variance of their predicted communication strength across four spatial regions of tumor and normal regions, allowing us to pinpoint signals most disrupted during malignant progression. From their regional interaction strength, many top variable L–R pairs show the pattern with higher predicted communication strength in the core and transitory regions compared to the leading edge and noncancer tissue. This pattern indicates that these interactions become progressively activated toward the center of the tumor, consistent with the heightened inflammatory and proliferative pressures of the core microenvironment. Such region-specific amplification points to key L–R interactions that may support tumor growth and contribute to OSCC progression.

Among the top variable ligand–receptor pairs (Fig. 3g), several adhesion-related interactions, including DSC2–DSG1, DSG1–DSC3, CDH1–CDH1, NECTIN1–NECTIN4, and F11R–F11R showed markedly higher predicted communication strength in the tumor core and transitory regions. These genes encode key components of desmosomes, adherens junctions, and tight junctions. Desmosomal cadherins (DSG/DSC) form the fundamental adhesive units that maintain epithelial integrity and whose loss promotes early tumor invasion [56]. E-cadherin (CDH1) supports cell adhesion within the epithelium and is frequently downregulated in OSCC, contributing to epithelial-mesenchymal transition (EMT) and aggressive tumor behavior [57, 58]. Nectins support cell–cell adhesion [59], and NECTIN4 is known to promote proliferation and migration in squamous cell carcinomas [60]. F11R/JAM-A, a tight-junction molecule, influences both adhesion and invasive potential in various cancers [61]. The predicted strongest DSC2–DSG1 communication occurs predominantly in the tumor core and the transitory region adjacent to the tumor edge (Fig. 4h). This pattern suggests that OSCC cells retain or reorganize epithelial adhesion within compact tumor nests, whereas the reduced signaling at the invasive edge reflects junctional weakening associated with partial EMT and increased motility. These adhesion-related pairs highlight a spatially coordinated shift in epithelial cohesion that parallels the transition from structurally cohesive tumor interiors to more invasive peripheral states.

**Fig. 4.**
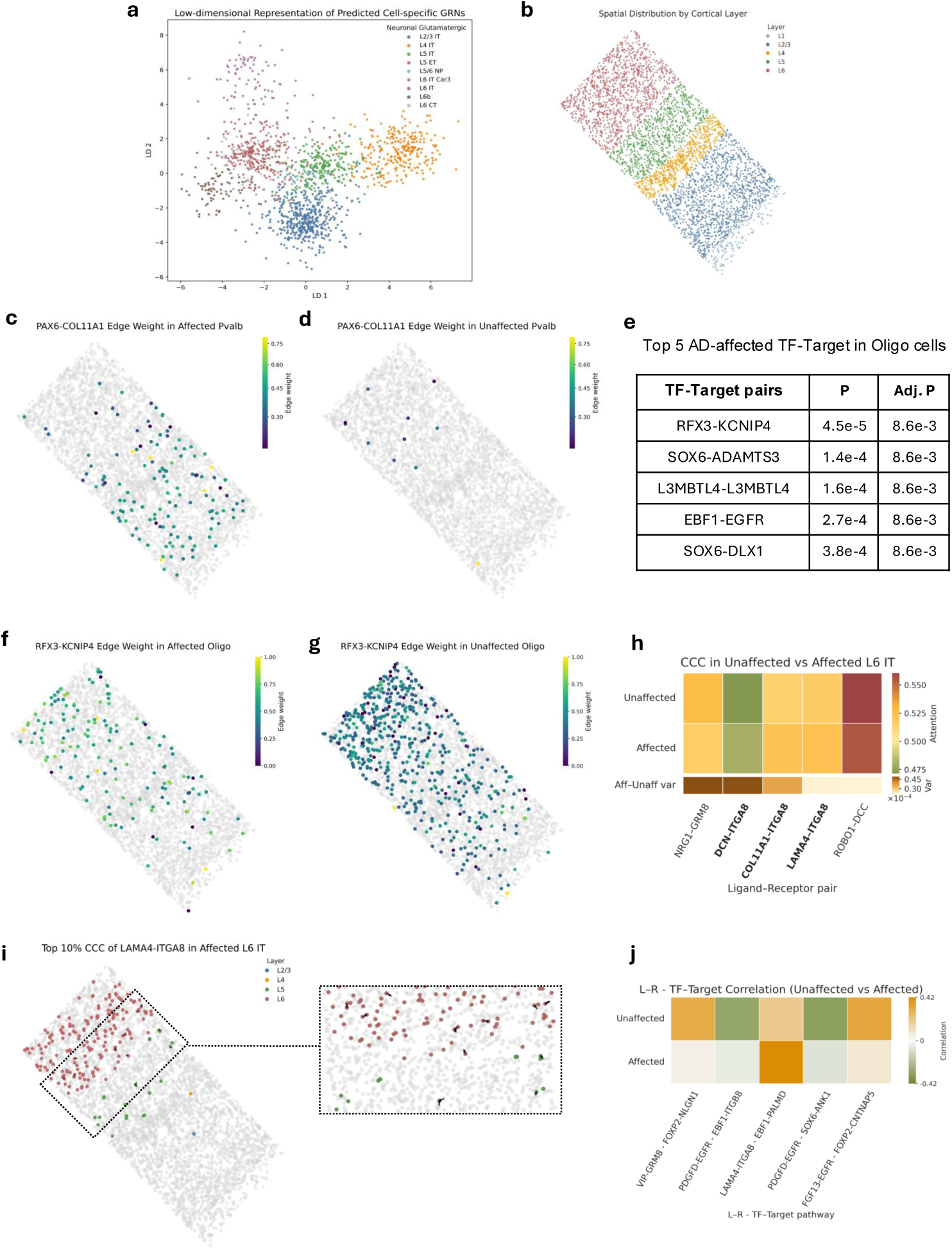
HEISN reveals spatially resolved AD-affected CCC and GRNs. (a) Low-dimensional representation of predicted cell-specific GRNs in glutamatergic neurons, where GRNs are projected into two dimensions using linear discriminant analysis (LDA). (b) Spatial annotation of cortical layers in the tissue. (c–d) Spatial distribution of the predicted interaction strength of the TF–target pair PAX6–COL11A in AD-affected and AD-unaffected Pvalb cells. (e) Top five significantly AD-affected TF–target pairs in the Oligo cell type. (f-g) Spatial distribution of the predicted interaction strength of the TF–target pair RFX3–KCNIP4 in AD-affected and AD-unaffected Oligo cells. (h) Heatmap of the top five ligand–receptor pairs with the highest variance in predicted communication strength between AD-affected and AD-unaffected L6 IT cells. (i) Spatial visualization of the top 10% strongest cell–cell communications mediated by the LAMA4–ITGA8 ligand–receptor pair in AD-affected L6 IT cells. (j) Heatmap of top 5 ligand-to-target signaling pathways showing a strong correlation in at least one condition and the highest cross-condition variance in correlation between AD-affected and AD-unaffected cells.\

Two additional high-variance pairs, EFNA1–EPHA2 and GRN–SORT1, also peaked in the core and transitory zones. EPHA2 is strongly overexpressed in OSCC [62] and promotes proliferation, stemness, and therapy resistance [63], while its ligand EFNA1 enhances angiogenesis and tumor invasiveness [64]. Likewise, progranulin (GRN) supports cancer-cell proliferation, migration, and immune modulation [65], and its receptor SORT1 is upregulated in multiple aggressive cancers and promotes tumorigenesis [66]. The spatial distribution of EFNA1–EPHA2 and GRN–SORT1 activity highlights region-specific differences in signaling across the tumor. Higher activity in the tumor core may be associated with transcriptional programs linked to cellular growth and microenvironmental interactions, whereas decreased activity toward the tumor edge could indicate altered cellular states accompanying spatial transitions within the tumor.

To investigate whether inferred inter-spot communication is associated with intra-spot transcriptional regulatory activity in OSCC, we analyzed the spatial correlation between predicted ligand–receptor interaction strength and TF–target regulatory activity across tumor regions (Fig. 3i). We focused on L–R–to–TF–target pathways that showed obvious correlation in at least one region and ranked them by correlation variance, revealing spatial heterogeneity in signaling–regulatory associations. Notably, several pathways displayed positive correlations in the tumor core but negative correlations in transitory, edge, and noncancer regions, including THBS4–CD47 - JUN–NAMPT, GRN–SORT1 - CEBPE–MMP2, and DSC2–DSG1 - JUN–NAMPT, suggesting region-specific changes in the association between inter-spot signaling patterns and intra-spot transcriptional programs. In the top THBS4–CD47 - JUN–NAMPT pathway, CD47 is frequently upregulated in OSCC and associated with tumor aggressiveness, stemness, and immune evasion [67, 68], while NAMPT supports cancer cell metabolism and survival [69, 70]. The positive correlation in the tumor core may reflect coordinated activation of CD47-mediated signaling and JUN-driven NAMPT regulation to sustain metabolic adaptation and malignant phenotypes in the most aggressive tumor regions, whereas the negative correlation outside the core suggests a decoupling or suppression of this axis in less malignant spatial contexts.

### HEISN reveals spatially resolved AD-affected CCC and GRNs

Alzheimer’s disease (AD) is the leading cause of dementia and is characterized by complex molecular disruptions that alter CCC and GRNs, contributing to neurodegeneration. To examine these processes in a spatially resolved context, we applied HEISN to a MERFISH dataset from the middle temporal gyrus of an AD donor [71]. Compared with spot-based platforms such as Visium, MERFISH provides single-cell–resolution measurements, enabling assessment of HEISN across spatial transcriptomics technologies with different resolutions. Unlike tumors with well-defined boundaries, AD-affected and unaffected cells are spatially intermingled in brain tissue. In this setting, HEISN identifies spatial heterogeneity in CCC and GRNs between AD-affected and unaffected cells, highlighting disease-associated signaling variation. By jointly modeling intercellular communication and intracellular regulation, HEISN further suggests potential signaling–regulatory associations linking AD-related CCC patterns with intracellular regulatory variation.

The predicted cell-specific GRNs by HEISN capture variation in regulatory patterns across cortical layers, providing a representation of their relative organization in the inferred GRN space. As shown in the GRN scattered plot of glutamatergic neurons (Fig. 4a), we projected the inferred GRN representations into two dimensions using Linear Discriminant Analysis (LDA) with the predefined layer-associated neuronal subtype annotations. In this projection, L2/3 and L5 are positioned more closely than L2/3 and L4, despite the latter being spatially adjacent in the MTG region. After the feedforward circuit from L4 to L2/3, research shows the critical role of translaminar recurrent circuits between L2/3 and L5 in shaping cortical sensory representations [72]. L2/3 input can amplify sensory-evoked responses in L5 neurons and control the gain of cortical output [73], and L5 pyramidal cells are also confirmed to have excitatory feedback projection back to L2/3 neurons [72]. Besides, the GRN distributions of L4, L5, and L6 show an ordered organization in the projection that is broadly consistent with their relative cortical layer locations, providing a descriptive view of layer-associated variation in the inferred regulatory patterns.

We follow the method in the dataset to get AD-affected and -unaffacted supertypes of cells by comparing changes in supertype abundance across disease-related covariates [71] (Methods). By comparing both inter- and intracellular signaling strength and distribution difference between affected and unaffected cells under each cell type (Methods), HEISN identified candidate AD-associated interactions showing differential patterns between affected and unaffected cells and revealed their spatial variation across cortical layers in AD-affected cells.

In AD-influenced TF–target interactions, HEISN identifies regulatory patterns associated with AD pathology progression in both neuronal and non-neuronal populations. The TF–target relationships considered here are defined by prior regulatory annotations, with HEISN estimating cell-specific interaction strengths for these candidate pairs. In Pvalb cells, a GABAergic interneuron type derived from the medial ganglionic eminence (MGE), we further examined PAX6–COL11A1, one of the TF–target pairs with a low nominal *p*-value in the comparison between AD-affected and unaffected cells (Fig. 4c,d). HEISN identified the layer-wise variance in interaction strength particularly in the PAX6–COL11A1 pair, showing higher interactions in cortical layers L2/3 and L4, and lower interactions in L5 and L6. This pattern aligns with the known progression of Alzheimer’s disease pathology, where the superficial cortical layers (L2-L4) exhibit early vulnerability, while deeper layers (L5-L6) are affected at later stages [74]. Interestingly, compared to the unaffected cells, the affected cells are more distributed in the superficial layers, and show increased PAX6–COL11A1 interactions, which can be corresponding to the upregulation of PAX6 and COL11A1 in AD. COL11A1, identified as the candidate AD liability gene [75], encodes a subunit of collagen type XI which is presented as one of the components in the brain’s extracellular matrix [76], while PAX6 is significantly elevated in AD brains and contributes to amyloid-*β* (*Aβ*)and tau hyperphosphorylation [77], forming a feedback loop that promotes AD pathology [78].

In Vip neurons, a type of caudal ganglionic eminence (CGE)-derived interneuron, two TF–target pairs with low nominal *p*-values showed different interaction patterns between AD-affected and unaffected cells. The ID3-PDZD2 shows generally higher interaction strength in unaffected Vip cells, while SOX6-CTSS has more stronger interactions in affected Vip cells. Although the direct functions of SOX6 and PDZD2 in AD still need more studies, ID proteins have been implicated in the progression of AD, contributing to vascular dysregulation related to AD [79, 80], and CTSS expression is shown increased in AD compared to normal brain tissue, indicating it is a potential target for the diagnosis of AD [81, 82].

Among non-neuronal populations that were affected, Oligodendrocytes, which comprise the majority of non-neuronal cells in the neocortex, play essential roles in contributing to inflammatory processes in AD development [83]. Therefore, examining gene regulatory alterations in oligodendrocytes provides important insight into non-neuronal mechanisms underlying AD pathology. In this cell type, several top AD-affected TF–target pairs are closely associated with AD-related pathways (Fig. 4e). The top pair, RFX3–KCNIP4, shows higher interaction strength in AD-affected cells (Fig. 4f,g), consistent with KCNIP4’s role in promoting *Aβ* production through its interaction with presenilins, a key component of the *γ*-secretase complex that generates *Aβ* peptides [84]. This enhanced interaction may reflect transcriptional activation linked to increased amyloidogenic processing in affected cells. In contrast, the SOX6–ADAMTS3 pair exhibits stronger interactions in unaffected cells. Since ADAMTS3 degrades Reelin, a neuroprotective protein that counteracts *Aβ* toxicity [85], its reduced regulation in affected cells may represent a loss of protective signaling during disease progression. Additionally, EGFR appears among the top affected pairs, aligning with evidence that EGFR overactivation contributes to *Aβ*-induced neuroinflammation and memory loss in AD [86].

We further analyzed cell–cell communication differences between AD-affected and unaffected cells to identify ligand–receptor signaling pathways most altered in Alzheimer’s disease. In L6 intratelencephalic (IT) neurons, which form long-range cortical projections critical for information integration and cognitive function—processes known to decline in AD, the most variable L–R pairs distinguished unaffected from AD-affected states (Fig. 4h). Unaffected cells showed stronger NRG1–GRM8 and ROBO1–DCC interactions, consistent with NRG1 mediating ERBB-dependent neuroprotective cues and GRM8 supporting synaptic modulation and excitatory balance. In contrast, AD-affected cells exhibited higher DCN–ITGA8, COL11A1–ITGA8, and LAMA4–ITGA8 interactions, indicating a shift toward extracellular matrix remodeling and integrin-mediated adhesion.

By analyzing the spatial distribution of the top signaling edges with the strongest predicted communication strength, we observed that the LAMA4–ITGA8 signal in L6 IT neurons was strongest in L5 and the adjacent half of L6 (Fig. 4i). This spatial bias likely corresponds to vascular basement membrane–derived LAMA4 concentrated in L5 [87], where cortical microvessels are most abundant. In Alzheimer’s disease, the vascular basement membrane thickens and undergoes compositional changes, potentially amplifying ECM-derived cues near vessels. Because many L6 IT neurons extend apical dendrites into L5, their close proximity to these vascular regions facilitates exposure to altered ECM ligands, explaining the peak in LAMA4–ITGA8 signaling near the L5/L6 interface.

In oligodendrocytes, among the top AD-affected edges, NRG1–GRM8 shows higher interaction strength in AD-affected cells than in unaffected cells. Spatially, these interactions are strongest in layer 6 (L6), where dense axonal networks provide a concentrated source of NRG1, facilitating close contact between axons and oligodendrocytes. Both oligodendrocytes and oligodendrocyte precursor cells (OPCs) are highly enriched in deep cortical layers, increasing the likelihood of such axon–glia interactions. In Alzheimer’s disease, elevated axonal stress, metabolic burden, and perivascular or extracellular matrix remodeling within deep layers may further enhance the demand for oligodendroglial support and remyelination. Consequently, oligo-involved communication—both incoming and outgoing—becomes more prominent in L6, reflecting an adaptive response to deep-layer vulnerability and axonal dysfunction in AD.

To further explore the association between cell–cell communication and intracellular gene regulatory activity during AD progression, we performed a similar ligand–receptor to TF–target correlation analysis on the AD dataset, comparing affected and unaffected cells (Fig. 4j). By focusing on pathways that exhibited a clear correlation in at least one condition and ranking them by correlation variance, we identified signaling–regulatory associations that are selectively altered in AD-affected cells. Among these, the LAMA4–ITGA8 - EBF1–PALMD pathway showed higher correlation in affected cells than unaffacted cells. Laminin-related extracellular matrix remodeling has been implicated in AD and other neurodegenerative contexts, including alterations in brain basement-membrane and extracellular-matrix organization [88, 89]. EBF1 has also been reported as an AD-related factor associated with progression from mild cognitive impairment to AD [90]. The elevated correlation of this pathway in affected cells may therefore reflect coordinated variation between extracellular matrix-associated signaling and intracellular regulatory activity during disease-associated tissue remodeling.

## Discussion

In this study, we present HEISN, a hierarchical graph neural network framework for jointly inferring spatially varying CCC and GRNs from spatial transcriptomics data. By jointly modeling extracellular ligand–receptor signaling with intracellular regulatory programs, HEISN addresses a central limitation of existing approaches that infer these processes independently or at coarse resolutions. The hierarchical design enables reciprocal information exchange between intercellular and intracellular representations and is biologically motivated by the interplay between extracellular signaling and intracellular regulatory states. By combining these complementary sources of information, HEISN provides cell- or spot-specific representations of spatial variation in communication and regulatory patterns.

Across diverse simulation settings, HEISN consistently achieved favorable performance across the evaluated CCC and GRN inference metrics, demonstrating improved accuracy and robustness in prioritizing biologically relevant interactions. Applications to oral squamous cell carcinoma and Alzheimer’s disease datasets further showed that HEISN can uncover spatially organized signaling dynamics associated with tumor architecture and disease-specific cellular states.

Despite its advantages, HEISN has several limitations that could be addressed in future work. First, HEISN is an association-based inference framework rather than a causal discovery method. It operates on observational spatial transcriptomic data and is trained through gene-expression reconstruction within a biologically defined candidate interaction space. Therefore, accurate reconstruction does not uniquely identify the underlying causal signaling, and the inferred CCC and GRN scores may reflect biological interactions together with shared cell states, spatial autocorrelation, latent confounding, and technical variation. In addition, HEISN does not explicitly disentangle cell-intrinsic variation from spatially induced variation. Establishing causal or mechanistic interpretations would require additional assumptions and complementary information, such as perturbational, longitudinal, or other interventional measurements, together with explicit causal-identification or disentanglement strategies [91–95]. Moreover, performance on synthetic benchmarks does not necessarily guarantee recovery of biologically valid causal structure in real systems [96]. Accordingly, HEISN predictions should be interpreted as biologically constrained candidate interactions and spatial associations that can prioritize hypotheses for subsequent experimental validation.

Second, the accuracy and robustness of HEISN depend on the quality of the input gene expression measurements. Sparsity, batch effects, and measurement noise may affect the stability of inferred CCC and GRN scores, particularly in lowly expressed genes or interactions. Future work could incorporate denoising, batch correction, or uncertainty-aware modeling to improve robustness to these technical factors. Third, the current framework extracts microenvironmental information mainly from gene expression profiles and spatial locations of cells or spots. This limitation could be alleviated by integrating multimodal data, including spatial epigenomics, spatial proteomics, and tissue histology images, which would enable more comprehensive modeling of spatially varying signaling and regulatory patterns. Finally, the resolution of HEISN for CCC and GRN inference is constrained by the spatial transcriptomics technology used. Future work could focus on decomposing mixed gene expression signals at the spot level to enable true single-cell–resolution inference of intercellular communication and gene regulation.

In the biological case studies, the differential analyses further rely on predefined disease-associated cell populations or tissue regions and do not explicitly model residual spatial dependence among nearby observations. Such dependence may affect the calibration of conventional spot- or cell-level rank-based tests. However, these biological states and regions can themselves exhibit characteristic spatial organization, such that spatial variation cannot be cleanly separated from the biological signal of interest without additional modeling assumptions. Accordingly, these differential results should be interpreted as state- or region-associated interaction patterns rather than spatially independent effects. Biological validation is also constrained by the limited availability of replicated spatial datasets with matched orthogonal measurements. The OSCC and AD case studies are each based on a single sample and are intended primarily to illustrate disease-associated interaction patterns. Validation across independent donors and additional perturbation- or chromatin-based measurements would further strengthen the reproducibility and functional interpretation of the inferred interactions.

Overall, HEISN provides a unified and scalable approach for modeling the interplay between intercellular and intracellular signaling in spatially resolved tissues, advancing the ability to study spatial signaling dynamics underlying tissue organization and disease progression.

## Methods

### HEISN method

HEISN consists of two graph layers: an intracellular graph and an intercellular graph, which model gene–gene interactions within individual cells and cell–cell communication across space, respectively. An intracellular model is trained to encode cell-specific regulatory information, which is then injected as node features into the intercellular graph. Through hierarchical training, the two graph layers are jointly updated, enabling the simultaneous inference of cell–cell communication and gene regulatory networks. In HEISN, the predicted CCC and GRN edge weights represent model-supported association patterns within the prior-defined candidate space rather than direct causal effects. Note that when spot-based spatial transcriptomics data are analyzed in this study, intracellular and intercellular interactions are interpreted as intra-spot and inter-spot interactions, respectively.

#### Intracellular level: gene-level graph structure

In a spatial transcriptomics dataset with N spots or cells and M genes, for each cell or spot *i*, we build an undirected, unweighted intracellular graph, 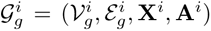. Each gene serves as a node in the graph so that node number 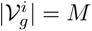 and its expression level in cell or spot *i* is used as the node feature, which compose of node feature matrix **X***^i^* ∈ R*^M^*^×1^. The adjacency matrix **A***^i^* ∈ R*^M^*^×*M*^ represents the GRN matrix, where 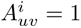 if there is an edge between gene *u* and gene *v*, and 0 otherwise, indicating a potential regulatory interaction between the two genes. Before inferring spatially varying GRNs, all cells or spots are initialized with the same GRN, **A***^i^* = **A***^initial^,* ∀*i* ∈ {1*, …, N*}, where **A***^initial^* is derived from prior biological knowledge in public databases and captures the global gene–gene interaction structure across the whole tissue.

#### Intracellular level: VGAE structure for joint GRN and gene expression modeling

To unsupervisedly learn from graph-structured intracellular data, we adopt the VGAE framework as the backbone of our intracellular model, and further incorporate an additional gene expression decoder. This enables the model to extract intracellular activity embeddings for each cell or spot, while jointly capturing the relationship between gene expression patterns and gene–gene regulatory interactions. Specifically, the framework consists of an encoder and multiple decoders that probabilistically map the intracellular gene graph into a latent space. From the latent representations, the model simultaneously reconstructs the node features (gene expression) and the adjacency matrix (GRN) from latent features.

For clarity, we describe the encoder for a single cell or spot *i* and omit the cell index in the following equations. The encoder maps the intracellular gene graph (**X**, **A**) to a variational posterior distribution over latent gene embeddings **Z** ∈ R*^M^*^×1^. Specifically, the variational posterior *q*(**Z** | **X**, **A**) is parameterized by a mean matrix ***µ*** and a standard deviation matrix ***σ***, where each latent variable is modeled as a Gaussian distribution:

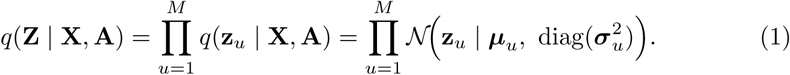

where *q*(·) denotes the variational posterior learned by the encoder, and N (·) represents a multivariate Gaussian distribution with diagonal covariance.

The encoder is implemented using a two-layer graph convolutional network (GCN). The first layer projects the input node features into a lower-dimensional hidden representation, while the second layer outputs the mean and log standard deviation of the latent variables. Specifically, we have:

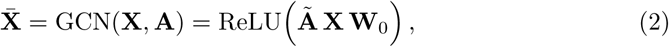

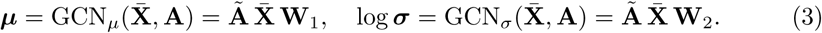

where **W**_0_, **W**_1_, and **W**_2_ are learnable weight matrices. The function ReLU(·) = max(0, ·). The normalized adjacency matrix is defined as 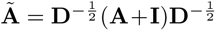 where **I** is the identity matrix and **D** is the diagonal degree matrix with *D_uu_* = ∑*_v_* (*A_uv_*+*I_uv_*).

Given the mean ***µ*** and standard deviation ***σ***, the latent representation **Z** is obtained via the reparameterization trick [97]:

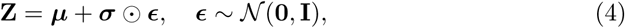

where ⊙ denotes element-wise multiplication.

Two decoders are employed to reconstruct the latent representation **Z** into the gene regulatory network (GRN) and the gene expression matrix, respectively. The GRN decoder reconstructs the adjacency matrix by computing inner products between latent node embeddings:

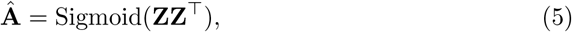

where Sigmoid(·) denotes the element-wise sigmoid activation function, modeling the probability of regulatory interactions between gene pairs. Because the inner-product decoder produces a symmetric adjacency matrix, HEISN estimates interaction strengths but does not infer regulatory directionality. Directional information used in downstream analyses is inherited from the prior-defined candidate interactions rather than learned by the decoder.

The gene expression matrix is reconstructed using a two-layer fully connected neural network:

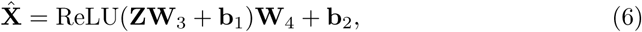

where **W**_3_, **W**_4_ are learnable weight matrices and **b**_1_, **b**_2_ are bias terms.

During training, each entry of the adjacency matrix is treated as a binary classification task, and the sigmoid activation is retained to model the Bernoulli likelihood of edges. During the subsequent hierarchical inference stage, we remove the sigmoid activation and use the pre-sigmoid inner product **ZZ**^⊤^ as the final predicted GRN, which provides continuous-valued interaction strengths.

Together, The training objective consists of the adjacency matrix reconstruction loss, the gene expression reconstruction loss, and a Kullback–Leibler (KL) divergence, defined as:

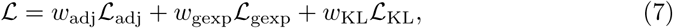

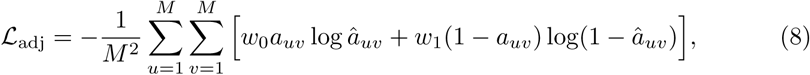

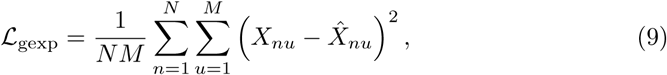

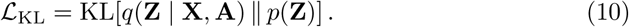

where *L_adj_* is a weighted binary cross-entropy loss for adjacency matrix reconstruction, *â_uv_* denotes the predicted probability of a regulatory interaction between gene *u* and gene *v*, *w*_0_, *w*_1_ are used to mitigate class imbalance. The gene expression reconstruction loss L*_gexp_* is defined as the mean squared error (MSE). KL[*q*(·) || *p*(·)] is the KL divergence between *q*(·) and *p*(·).

#### Intracellular level: VGAE training data simulation

Before training, we construct an initial GRN matrix **A***^initial^* ∈ R*^M^*^×*M*^ to represent global gene regulatory relationships across the whole tissue. Non-zero entries in **A***^initial^* indicate potential regulatory interactions between gene pairs, which are initialized based on available prior knowledge of gene-regulatory relationships. The presence of an edge in **A***^initial^* does not imply that the corresponding interaction is active in every cell or spot. Instead, these interactions are context-dependent and may exhibit spatially varying patterns across the tissue. We use **A***^initial^* as a shared structural prior and initialization for all cells or spots in the subsequent intracellular GRN inference process, providing a candidate interaction space that constrains where regulatory relationships may occur.

We train the VGAE to learn the general relationship between the GRN matrix and its gene expression in this dataset, which aims to give any pair of GRN and corresponding gene expression, the model is able to encode them to a meaningful embedding and than can decode it back to the given GRN and gene expression pair. To construct the training dataset for the VGAE, we perform data augmentation based on the initial GRN **A***^initial^* to generate a set of *N* gradually varying GRNs. For each augmented GRN, we use the simulation tool scMultiSim [37] to generate the corresponding gene expression data, following the reference expression distribution conditioned on the given GRN. The GRN augmentation process follows the dynamic GRN generation strategy in scMultiSim: starting from **A***^initial^*, each new GRN is obtained by randomly adding *n_changing* new edges and deleting *n_changing* existing edges between candidate intracellular signal senders (e.g., TFs and receptors) and their target genes. Although newly added edges may be assigned non-unit weights during augmentation, edge weights are ignored in our setting, as we model intracellular GRNs as unweighted graphs. In our experiments, we set *n_changing* to 5 to ensure smooth structural variations across augmented GRNs. To isolate the relationship between gene expression and GRN structure, gene expression simulations are conducted solely based on the augmented GRNs, without incorporating additional factors such as cell–cell interactions and cell types.

#### Intercellular level: cell- or spot-level graph structure

To model the local microenvironment of each cell or spot and infer potential intercellular communication, we construct a directed intercellular graph G*_c_* = (V*_c_,* E*_c_,* **H**, **E**), where each node represents a cell or spot. The node set satisfies |V*_c_*| = *N*. The edge set E*_c_* encodes activated ligand–receptor interactions between spatially neighboring cells or spots, representing possible information flow directions. Two nodes *i* and *j* are considered neighbors if their spatial distance *d_ij_* satisfies *d_ij_*≤ *d*_threshold_, where *d*_threshold_ is a predefined distance threshold. For a ligand gene *l* expressed in cell or spot *i* and its corresponding receptor gene *r* expressed in a neighboring cell or spot *j*, we add a directed edge *i* → *j* associated with the ligand–receptor pair 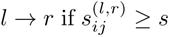, where 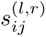 is computed as the product of the expression levels of ligand *l* in cell *i* and receptor *r* in cell *j*. Here, *s*_threshold_ is a predefined ligand–receptor expression-product score threshold.

The node feature matrix 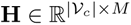 encodes intracellular gene activity representations for all cells or spots. Each row **h***_i_* ∈ **H** corresponds to the intracellular latent embedding **Z***^i^* produced by the encoder of the pretrained intracellular VGAE model, which integrates gene expression **X***^i^* and gene regulatory network **A***^i^* for cell or spot *i*. The edge feature matrix 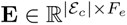 collects communication-related attributes for all intercellular edges. Each edge feature vector includes the spatial distance *d_ij_* between cells, the indices of the ligand gene *l* and receptor gene *r*, and the corresponding ligand–receptor expression-product score 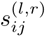

#### Hierarchical training: message passing training on graph attention network

After constructing both the intracellular gene graphs and the intercellular graph, we perform the final joint training stage to infer CCC scores and spatially varying intracellular GRNs. We adopt a graph attention network (GAT)–based message passing framework, where intracellular information is propagated through intercellular communication pathways, and both graph levels are jointly updated under the supervision of gene expression reconstruction. At the intracellular level, all cells or spots are initialized with the same prior GRN **A***^initial^*. For each cell or spot *i*, the pretrained intracellular VGAE encoder takes the gene expression matrix **X***^i^* and the shared GRN **A***^initial^* as input to produce an initial latent embedding **Z***^i^*. These embeddings serve as node features in the intercellular communication graph. During message passing on the intercellular graph, node embeddings are iteratively updated via GAT layers, which aggregate information from neighboring cells or spots. The learned attention coefficients in the GAT reflect the relative importance of ligand–receptor pairs in mediating intercellular communication and are used to quantify CCC scores. The updated intracellular embeddings are subsequently fed back to refine cell-specific intracellular GRNs, enabling the model to capture spatially varying regulatory interactions across the tissue.

For a directed edge from source cell *i* to target cell *j* associated with a ligand–receptor gene pair (*l, r*), we denote the corresponding edge feature as 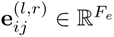, and the node features as **h***_i_,* **h***_j_*∈ R*^M^*. The unnormalized attention score for this edge is computed as

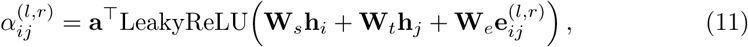

where 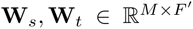 and 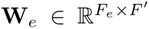 are learnable linear transformations applied to source node features, target node features, and edge features, respectively, and **a** ∈ R^*F*′^ is a trainable attention vector.

To normalize attention scores across all incoming edges of node *j*, a softmax function is applied:

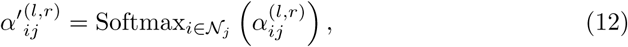

where N*_j_* denotes the set of neighboring cells sending signals to cell *j*. The normalized attention coefficients 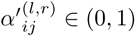 represent the relative contributions of neighboring interactions to the target node. To enable global comparison of CCC strength across the dataset, we use the pre-softmax attention values 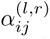 as raw CCC scores, where larger values indicate higher likelihood or stronger contribution of the corresponding ligand–receptor interaction.

Compared with standard GAT message passing, we update node features by explicitly incorporating source node features, target node features, and edge attributes. The updated feature of target node *j* is defined as

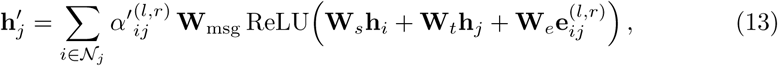

where 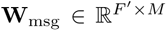 is a learnable linear transformation applied after the ReLU activation.

After message passing, the GAT produces an updated node feature matrix 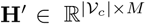 where each row **h**_*i*_′ represents the refined intracellular embedding for cell or spot *i*. Each updated embedding **h**_*i*_′ is then fed into the pretrained VGAE decoder to reconstruct the predicted gene expression 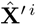 and GRN matrix 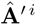.

The intercellular message passing process is supervised by gene expression reconstruction. Specifically, we minimize the MSE between reconstructed and observed gene expression:

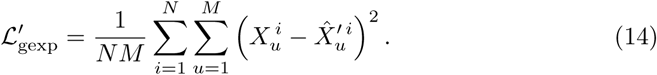

Since the intracellular VGAE has been trained to capture the relationship between gene expression and GRN structure in the latent space, accurate reconstruction of gene expression implies that the updated embeddings can effectively recover cell- or spot-specific GRNs. As a result, intercellular attention weights are jointly optimized to capture associations between surrounding microenvironmental signaling patterns and intracellular regulatory representations.

### Benchmarking on simulation data

#### Spatial transcriptomics dataset simulation with links from extracellular signaling to intracellular interactions

scMultiSim provides us the opportunities to simulate spatial transcriptomics dataset incorporating the influence of gene regulatory networks and cell–cell interactions to gene expression. However, it treats the CCC and GRN as independent inputs to influence gene expression separately without establishing any direct connection between them. This limits its ability to reflect coordinated signaling and regulatory patterns, as extracellular signals from the sender cell can further influence the downstream intracellular interactions in the receiver cell. Here, based on scMultiSim, we extended the simulation framework by modeling the full signaling pathway from ligands to target genes, explicitly incorporating the influence of CCC on the GRNs of individual cells, which enables a more realistic and biologically grounded benchmarking environment for evaluating GRN and CCC inference methods.

To prepare for the CCC, we first randomly generated the ligand-receptor list and uniformly generated the cell locations in which cells’ with closer ids will have a closer distance in the space. For the cells in the space, we generate the CCC edges between cells and their neighborhood cells based on the given interaction probability and randomly select the interacting ligand-receptor pair from the L-R list. In our experiments, we define the interaction probability as 0.9 and neigorbood distance threshold as 1, so four neighbors are considered for each cell.

In preparing the varying GRNs for each cell, we include receptor genes together with TF genes in the gene regulation matrix as potential intracellular signal senders, allowing us to involve the effect of receptor-to-transcription factor (TF) interactions. These interactions can subsequently alter downstream TF–target regulation, thereby establishing a continuous signaling path from ligand binding to gene expression changes. While we retain the original dynamic behavior of GRNs within each cell to reflect the impact of various microenvironmental factors beyond CCC, we further modify each cell’s GRNs based on ligand–receptor interaction received by this cell. For the receptors that received signals from neighborhood cells, we randomly pick part of the TFs in the GRN to build the signaling path from receptors to TFs, and for the affected TFs, we further change their regulation relationship to target genes to build the link from the ligand in the sender cell to the target gene in the receiver cell.

We modified scMultiSim to accept predefined cell locations, CCC relationship and cell-specific GRNs which include the influence from CCC, for gene expression simulation. In the GRNs, we involved receptors as additional regulators besides TF genes, which will be encoded in the cell-identity factors (CIFs) and gene identity vectors (GIVs) matrix together for the kinetic parameter calculation in the simulation process. For other parameter setting in the simulation, to exclude other influences and focus more on the extracellular and intracellular, we used the phylogenetic tree with only one node representing one cell type and no specific differentiation trajectory for cells. Except for the gene number, cell number, and noise level (*intinsic.noise*) which we change in the benchmarking experiments, we set all other parameters following their default values in scMultiSim.

#### Simulation data preparation and evaluation details

In the simulation data preparation, for experiments with varying noise levels, datasets with 2,000 cells and 100 genes shared the same ground-truth CCC and GRNs to avoid introducing confounding variables. This shared ground truth included 10 ligand–receptor pairs and 3 TFs regulating 77 target genes. For the setting with 200 genes, we constructed more complex networks consisting of 20 ligand–receptor pairs and 6 TFs regulating 154 target genes. For all simulations, parameters other than the noise level were held constant. Specifically, we set *max.neighbors* to 4, restricting each cell to interact with at most its four neighboring cells. We used *tree* as *Phyla1*, a differentiation tree with a single branch, and set *num.cifs* to 50 with *diff.cif.fraction* set to 0.8.

For the GRN evaluation, we considered the genes of TFs, targets, ligands and receptors as prior knowledge. Model predictions were evaluated only on these potential signaling interactions, including all TF–target and receptor–TF pairs, to assess how well each method captures dynamic GRN patterns across cells. Because HEISN produces symmetric interaction scores, edge directions in the evaluation follow the prior-defined candidate orientations. For each annotated pair *u* → *v*, the corresponding matrix entry *A_uv_* was used as the prediction score. Within the candidate set, each gene pair was represented only in its annotated direction, such that the symmetric counterpart *v* → *u* was not included as a separate candidate.

All candidate edges within the evaluation space were ranked according to their predicted interaction scores. EP was calculated as the fraction of ground-truth edges recovered among the highest-ranked predictions, using a score cutoff determined by the number of ground-truth edges. The EPR was then calculated by normalizing EP by the expected precision under random ranking, defined by the ground-truth edge density within the evaluation space. In addition, we calculated the AUPRC from the ranked prediction scores and reported the AUPRC ratio by normalizing the observed AUPRC by the same random-ranking expectation. Thus, both EPR and AUPRC ratio have a random-level reference value of 1. For cell-specific GRN inference, metrics were calculated for each cell against its corresponding ground-truth GRN and then averaged across cells. For cell-type–level methods, all cells of the same type were assigned the same predicted GRN and evaluated against their corresponding cell-specific ground-truth networks.

For CCC evaluation, the same evaluation metrics and procedure were used. A predicted edge was considered a true positive if its sender cell, receiver cell, ligand, and receptor matched a ground-truth interaction. For cell-type–level CCC inference methods, all neighboring cell pairs belonging to the same sender–receiver cell-type pair were assigned the corresponding predicted communication strength before evaluation.

#### Running GRN and CCC inference methods

In the HEISN setup, the initial GRN is defined as a whole-tissue interaction matrix in which all potential intracellular signaling interactions, including TF–target and receptor–TF pairs, are initialized as 1. These interactions indicate possible edges at the tissue level, but do not imply that the corresponding edges are present in every individual cell. For the initial CCC network, we set the distance threshold *dis_threshold* to 1, such that each cell interacts only with its four neighboring cells, and initialized the ligand–receptor expression-product score threshold *comm_score* to 0, thereby considering all co-expressed ligand–receptor pairs as activated. To mitigate variability arising from stochasticity in our model training, we performed 5 independent runs for each experiment and report the averaged results. For HEISN training, the intracellular VGAE and intercellular GAT were optimized using the Adam optimizer with a learning rate of 0.001. The VGAE and GAT were trained for 90 and 100 epochs, respectively. For VGAE training, *w*_adj_, *w*_gexp_, *w*_KL_, and *w*_1_ were set to 1, and *w*_0_ was set to 20. Unless otherwise specified, the same hyperparameter configuration was used across all simulation and real-data experiments. Runtime and peak memory usage were measured using CPU-only computation. For the representative simulated dataset containing 2,000 cells and 100 genes, VGAE training required approximately 15 minutes per run with a peak memory usage of approximately 619.09 MB, while GAT training required approximately 6 minutes per run with a peak memory usage of approximately 1.63 GB.

For GRN inference benchmarking, locCSN was applied to simulated cells after Leiden clustering at a resolution of 1, with the resulting clusters used as cell-type labels. For locaTE, we adopted the undirected inference mode without dynamical information, as no temporal or dynamical data are available in the simulation datasets. We computed the required *X*_PCA_ by applying principal component analysis (PCA) to the gene expression matrix with 25 principal components, and constructed the cost matrix *C* from a *k*-nearest neighbor graph in the PCA space with *k* = 25. All remaining parameters were set to their default values. For GRNBoost2, we provided a TF list containing both TFs and receptor genes, since both can act as intracellular signal senders in the simulation setting, and applied the method directly to all cells without cell-type grouping. For CeSpGRN, we set the parameters *bandwidth*, *n_neigh*, *lamb*, and *max_iters* to 0.1, 30, 0.1, and 1000, respectively. For SVGRN, our previously developed method for spatially varying GRN inference, we followed the default two-stage inference procedure. In Stage 1, a tissue-level GRN was first estimated with prior TF information, followed by Stage 2 to obtain cell-specific GRNs. The *α* and *β* parameters in the Stage 1 training objective were set to 5 and 100, respectively, and the RBF kernel bandwidth used in Stage 2 was set to 4. These settings were used for the primary comparison shown in Fig. 2.

For CCC inference benchmarking, we enforced a consistent spatial constraint across all methods by restricting interactions to the four nearest neighboring cells. For cell-type-level methods, including Giotto, NICHES, and SpaTalk, the simulated cells were first clustered using the Leiden algorithm with a resolution of 1, and the resulting clusters were used as cell-type labels. In CellNEST, we trained the model for 80000 epochs and set the preprocessing parameters *spot_diameter* to 0.5 and *neighborhood_threshold* to 1. In Giotto, we set the number of nearest neighbors to *k* = 4 and the parameter *random_iter* to 500. For both NICHES and COMMOT, we similarly applied a distance restriction of 1 to limit cell–cell interactions. In SpaTalk, we provided the model with all TF-target and receptor-TF pairs in the pathway list, enabling the incorporation of downstream intracellular interactions into the CCC inference process.

### Biological dataset preparation and experiment result analysis

In the OSCC dataset, we applied our method to sample 2, which contains 1,836 spots across the tissue and 36,601 genes in total. We first curated a ligand–receptor (L-R) list provided with the OSCC dataset, removed pairs with zero interaction probability, and retained 172 L–R pairs. The TF–target gene pairs were obtained from the TRRUST v2 database [98]. After selecting pairs whose genes overlapped with those in the OSCC dataset, we obtained 212 TF–target pairs. By combining all TFs, target genes, ligands, and receptors, we ultimately selected a subset of 167 genes, on which all subsequent experiments were conducted. To alleviate data sparsity, we applied the gene expression imputation method MAGIC [99] as a denoising and imputation step to recover expression patterns that may be obscured by dropout and technical noise.

In the Alzheimer’s disease (AD) brain dataset, we conducted experiments on sample H21.33.014, which contains 4,013 cells and 180 genes. We curated L–R pairs from OmniPath [100], NicheNet [2], and datasets from Ximerakis et al. and BaderLab [101], as collected in a public L–R repository [3]. From these resources, we selected 44 L–R pairs whose genes overlapped with those in the brain dataset. We further collected 215 TF–target pairs from TFLink [102] and the ENCODE Transcription

Factor Targets dataset [103]. These broader regulatory resources were incorporated to improve prior coverage for the AD MERFISH dataset, whose 180-gene panel has limited overlap with TRRUST. After identifying overlapping genes between the curated interaction pairs and the dataset, we retained a total of 106 genes for subsequent experiments. To identify AD-affected cell supertypes, we followed the methodology described in SEA-AD [71], which characterizes disease-associated supertypes based on changes in supertype abundance across disease covariates in single-nucleus transcriptomics. Specifically, AD-affected supertypes were defined as those with a mean inclusion probability greater than 0.8 across models of cognitive status, Alzheimer’s disease neuropathological change (ADNC), and continuous pseudoprogression score (CPS).

Raw gene expression data were log-normalized, and all experiments were conducted using the resulting normalized expression values. The initial regulatory matrix **A***^initial^* was constructed from the curated TF–target relationships described above, with the corresponding TF–target entries initialized to 1 and other entries initialized to 0 before model training. For initial CCC network construction, spatial neighbors were defined using distance thresholds *dis_threshold* of 1.5 and 35 for the OSCC and AD datasets, respectively, and the ligand–receptor expression-product score threshold *comm_score* was set to 0 for both datasets.

To train the VGAE model for gene expression and GRN encoding and decoding, we first constructed initial GRNs for each spatial transcriptomics dataset based on the corresponding TF-target lists. Specifically, an interaction value of 1 was assigned to each TF-target pair in the GRN adjacency matrix. Using these initial GRNs, we applied the same GRN augmentation strategy to simulate dynamic GRNs for all spots. To simulate gene expression at each spot, we employed scMultiSim and followed the procedure described in the original framework to estimate the kinetic parameters *k*_on_, *k*_off_, and *s* from the corresponding real gene expression data, such that the simulated expression profiles matched the reference distributions. To exclude additional sources of variability, the noise level was set to 0 during the simulation. Using the augmented GRNs and simulated gene expression data, we trained a VGAE model for each biological dataset. During the subsequent hierarchical training stage, to reduce variability across different runs of the model, we performed inference training five times for each biological dataset and conducted all downstream analyses using the averaged results.

To identify differentially distributed TF-target regulatory interactions, we performed Wilcoxon rank-sum tests on the predicted TF-target interaction strengths between cells from two regions or cell types. The resulting *p*-values quantify the likelihood that the two groups are drawn from the same underlying distribution. P-values were adjusted for multiple testing using the Benjamini–Hochberg false discovery rate (FDR) procedure, and TF-target pairs with adjusted *p <* 0.05 were considered significantly differentially distributed. In the OSCC experiments, we conducted pairwise comparisons between all regions, including the noncancer region, tumor core, transitory region, and leading edge. TF–target pairs that were significantly differentially distributed across all six region combinations after FDR correction were defined as tumor architecture–dependent regulatory pairs, yielding a total of 86 such interactions. To further characterize their regional patterns, we computed the average interaction strength of each pair within each region and ranked these pairs by the variance of their regional interaction strengths. In the AD experiments, Wilcoxon rank-sum tests were performed between AD-affected and unaffected supertype cells within each cell type. Interactions with FDR-adjusted *p <* 0.05 were considered statistically significant, while interactions with nominal *p <* 0.05 were retained as exploratory candidates for subsequent biological analyses.

To identify disease-influenced cellular communication, we analyzed the variance of predicted communication strength across different cellular conditions. In the OSCC experiments, we computed the average predicted communication strength of each L-R pair between spots within each region, including the noncancer region, tumor core, transitory region, and leading edge. L-R pairs were then ranked based on the variance of their predicted communication strength across these four regions. In the AD experiments, for each L-R pair, we calculated the average predicted communication strength of all communication edges either originating from or targeting affected or unaffected cells. We then compared the variance of predicted communication strength between affected and unaffected cells to identify disease-associated communication patterns.

HEISN jointly infers CCC and GRNs by integrating intercellular and intracellular signaling pathways, providing an opportunity to examine how cellular communication relates to gene-level regulatory activity. For each cell or spot, we first extracted TF-target interaction strengths from the predicted GRNs and computed the average interaction score of each L-R pair whose signaling edges converge on that cell from its local neighborhood. We then calculated the Spearman correlation between TF-target edge weights and L-R interaction scores across cells. This analysis was performed separately for different biological conditions. In the OSCC dataset, correlations were computed within the tumor core, transitory region, leading edge, and noncancer region, whereas in the AD dataset, correlations were calculated separately for affected and unaffected cells. All TF-target and L-R pairs were ranked by the variance of their correlation coefficients across regions or conditions, and we retained pairs exhibiting at least one correlation coefficient greater than 0.3. These pairs highlight condition-specific associations between ligand–receptor communication and downstream transcriptional regulation.

## Data availability

All biological datasets analyzed in this study were previously published and are publicly available, and no new experimental biological datasets were generated. The spatial transcriptomic data of OSCC are available in the National Center for Biotechnology Information’s Gene Expression Omnibus (GEO) database under accession code GSE208253. The MERFISH Alzheimer’s disease dataset can be obtained from the AWS s3 bucket of SEA-AD dataset at https://sea-ad-spatial-transcriptomics.s3.amazonaws.com/index.html#middle-temporal-gyrus/. The CosMx SMI breast multiomics dataset used for the matched RNA–protein benchmarking is publicly available from https://brukerspatialbiology.com/products/cosmx-spatial-molecular-imager/ffpe-dataset/cosmx-human-multiomic-breast-dataset/. The simulation datasets used for benchmarking are publicly available through the project GitHub repository: https://github.com/lyrrrr/HEISN.

## Code availability

HEISN is available at GitHub at https://github.com/lyrrrr/HEISN.

## Acknowledgements

Not applicable.

## Author contribution

H.W. supervised the project. Y.L. designed and implemented the HEISN framework, extended the simulation tool, conducted all experiments, and wrote the manuscript. X.Z. and Z.Y. reviewed and edited the manuscript. All authors reviewed and approved the manuscript.

